# BdelloBrowser: an integrated multi-omics browser for the predatory bacterium *Bdellovibrio bacteriovorus*

**DOI:** 10.64898/2026.12.15.774327

**Authors:** Kornel Milcarz, Jolanta Zakrzewska-Czerwińska

**Affiliations:** Department of Molecular Microbiology, Faculty of Biotechnology, University of Wrocław, Fryderyka Joliot-Curie 14a, 50-383 Wrocław, Poland

**Keywords:** *Bdellovibrio bacteriovorus*, bacterial predation, knowledge base, multi-omics, proteomics, transcriptomics, hydrolases

## Abstract

*Bdellovibrio bacteriovorus* is an obligate predatory bacterium that invades and kills other Gram-negative bacteria. It is studied both as a model of bacterial predation and as a source of antibacterial enzymes. Proteomic, transcriptomic, and genetic datasets for this organism are dispersed across supplementary tables, repositories, and publications. We developed BdelloBrowser, an interactive multi-omics browser for *Bdellovibrio bacteriovorus* strain HD100. For each catalogued locus, it integrates protein abundance across the predatory cycle, seven transcriptomic datasets, transcription start sites, a transposon-insertion screen, secreted proteins, a genome-scale metabolic model, predicted structures, protein association data, functional annotations, and a curated literature index. To demonstrate its utility, we examined when predicted hydrolytic enzymes are produced. Precomputed gene set enrichment analysis separates an early response, enriched in peptidases and cell wall-related functions, from a later response involving nucleic acid and amino acid metabolism. Of 95 predicted exported lytic hydrolases, nearly half are induced by 15 minutes after mixing with prey, during attachment and the onset of invasion, as are five experimentally characterized prey cell-wall-modifying enzymes. Many of these enzymes may therefore act on the prey cell envelope early in invasion. Integrating protein association, genomic context, secretion, and expression data also highlights two unstudied glycoside hydrolase family 13 enzymes predicted to be exported and encoded adjacent to a maltodextrin uptake system. Of the 95 candidates, 65 have no linked publication in the literature index. BdelloBrowser is freely available at https://vaceratti.github.io/BdelloBrowser/, runs in a web browser without installation or programming skills, and accepts user corrections and new datasets.

**Article summary:** *Bdellovibrio bacteriovorus* is a predatory bacterium that invades and kills other bacteria, including human pathogens. Data on its predation genes and proteins are scattered across publications and repositories. We developed BdelloBrowser, a free web resource that integrates these datasets at the gene level without programming skills. To demonstrate its utility, we screened the genome for predicted enzymes that may degrade prey. Nearly half of the exported hydrolases are induced by 15 minutes after mixing with prey, during attachment and the onset of invasion. Most have no linked publication in our literature index, giving researchers a shortlist for functional characterization.

## Introduction

*Bdellovibrio bacteriovorus* is a small, highly motile Gram-negative bacterium that exhibits an obligate predatory lifestyle. Its biphasic life cycle comprises a free-living attack phase, during which the predator actively searches for and attaches to Gram-negative prey cells, followed by an intraperiplasmic growth phase. After establishing contact with the prey, the predator penetrates the prey cell envelope and enters the periplasm, where it induces the formation of a rounded structure known as a bdelloplast. Within the bdelloplast, the predator grows and replicates at the expense of the prey before lysing the prey cell to release progeny. This distinctive life cycle has established *B. bacteriovorus* as a model organism for studying bacterial predation. Moreover, its ability to prey on a broad range of Gram-negative bacteria, including clinically relevant pathogens, has prompted interest in its potential application as a biological antibacterial agent (Banks et al. 2023; Lai et al. 2025).

Experimental approaches to studying this life cycle have advanced considerably in recent years. Time-lapse fluorescence microscopy enabled researchers to visualize the entire predatory cycle in living cells (Makowski et al. 2020), which was accompanied by substantial advances in the genetic toolbox. Newly engineered genetic tools allowed users to control the expression of heterologous genes (Salgado et al. 2024), while the characterization of promoters, ribosome-binding sites, and secretion signals has enabled the fine-tuning of protein production and export (Mihajlovic et al. 2025). More recently, inducible gene expression systems combined with CRISPR interference (CRISPRi) have made targeted gene knockdown possible (de Pierpont et al. 2025). As experimental tools for characterizing gene function in *B. bacteriovorus* become increasingly accessible, a major emerging challenge is identifying the most relevant candidate genes to target across different biological contexts.

High-throughput approaches have generated an increasing body of omics data for *B. bacteriovorus*. Quantitative proteomics revealed changes in protein abundance throughout the predatory cycle (Lai et al. 2025), while mass spectrometry identified predator proteins secreted into prey cells (Tyson et al. 2024). Transcriptomic studies characterized gene expression during the attack and growth phases, identifying transcription start sites and small RNAs (Karunker et al. 2013), and microarray analyses provided insights into the transcriptional response to initial prey contact (Lambert et al. 2010). Transposon sequencing further enabled genome-wide assessment of gene essentiality and the contribution of genes to predatory fitness in strain 109J (Duncan et al. 2019). Additional transcriptomic datasets describe the responses of *B. bacteriovorus* to indole, extracellular nutrients, biofilms of *Staphylococcus aureus*, and a quorum-sensing signal (Dwidar et al. 2015, 2017, 2021; Im et al. 2018).

Although each of these studies provides valuable insights into specific aspects of *B. bacteriovorus* biology, their findings remain dispersed across individual publications and data repositories. As the volume of available datasets increases, it has become increasingly challenging to identify relevant studies and compare their findings. This is further complicated by differences in experimental strains, prey species, sequencing, analytical platforms, and data-processing pipelines. Moreover, much of the underlying information remains accessible only through supplementary materials or raw repository records, complicating cross-study analysis.

Dedicated integrative databases have addressed similar challenges in other bacterial model organisms. For example, EcoCyc is an extensively curated knowledgebase for *Escherichia coli* (Karp et al. 2023), while SubtiWiki integrates information on genes, pathways, molecular interactions, and gene expression in *Bacillus subtilis* (Elfmann et al. 2025). MycoBrowser serves as a manually curated resource for mycobacterial genomes (Kapopoulou et al. 2011). To our knowledge, no comparable integrated resource is currently available for *B. bacteriovorus*.

The need for such a resource is particularly evident when we consider the hydrolytic enzymes employed by *B. bacteriovorus* during predation. The genome of *B. bacteriovorus* encodes an extensive repertoire of potential lytic enzymes, including approximately 150 predicted proteases and peptidases (Rendulic et al. 2004). The enzymes characterized to date largely participate in prey peptidoglycan remodeling, degradation of prey DNA, and prey cell lysis (Lerner et al. 2012; Kuru et al. 2017; Bukowska-Faniband et al. 2020; Banks et al. 2023; Lai et al. 2025). These activities make such enzymes attractive candidates for the development of antibacterial compounds and enzymatic tools (Martínez et al. 2012; Bratanis and Lood 2019). Nevertheless, relatively few of the predicted enzymes have been experimentally characterized. To prioritize candidates for further investigation, researchers would benefit from access to information on their expression profiles, potential secretion, and previous experimental characterization. At present, these data are scattered across multiple publications and databases.

Here, we present BdelloBrowser, an interactive multi-omics browser dedicated to *B. bacteriovorus* strain HD100. BdelloBrowser integrates available transcriptomic, proteomic, genetic, and functional data at the individual gene level. Each locus is linked to additional information, including predicted protein structures (Jumper et al. 2021), protein association data (Szklarczyk et al. 2023), conserved domains (Paysan-Lafosse et al. 2023), Gene Ontology annotations (Gene Ontology Consortium 2023), and functional classifications (Galperin et al. 2025). The resource also incorporates a genome-scale metabolic model (Herencias et al. 2020). Designed to facilitate access to and exploration of complex datasets without requiring programming skills, BdelloBrowser also supports community contributions to future updates. Here, we describe the development and functionality of the resource and demonstrate its application by examining the expression profiles of predicted hydrolases throughout the predatory cycle of *B. bacteriovorus*.

## Materials and Methods

### Implementation, genome annotation, and curation

BdelloBrowser is packaged as a single, self-contained HTML file in which all processed datasets are embedded. Filtering, plotting, and analysis run locally in a standard web browser. The resource therefore needs no server database, installation, or account, and its embedded datasets and core browsing functions remain available offline from a downloaded copy. Live queries, which require an internet connection, are sent on demand to UniProt (UniProt Consortium 2025), the AlphaFold Protein Structure Database (Varadi et al. 2024), STRING (Szklarczyk et al. 2023), and the RCSB Protein Data Bank. Protein structures are displayed with 3Dmol.js (Rego and Koes 2015). Filtered tables, gene lists, and sequences can be exported as CSV, XLSX, or FASTA files, and the XLSX exports include a README sheet that defines each column. The browser is hosted on GitHub Pages under the MIT license, and each release is archived with a version identifier. The data-processing and analysis code was developed with the assistance of the large language models Claude Opus 5.5, Claude Opus 5, and Claude Sonnet 5.5 (Anthropic), accessed through the claude.ai web interface and the Claude Code command-line tool in 2026. The models were prompted in natural language to draft, edit, and refactor Python and R scripts. The authors reviewed all code and verified every reported value against the primary datasets.

Gene models combine the RefSeq annotation of the HD100 genome (NC_005363.1, assembly GCF_000196175.1) with the UniProt reference proteome UP000008080 to yield 3645 loci. The catalog retains 90 short open reading frames that are present in UniProt but absent from RefSeq. These are flagged as potential missed genes, and four of them have direct mass-spectrometry support. Six RefSeq pseudogenes are also retained and flagged; of them, three carry high peptide counts consistent with translation. Gene symbols were assigned in a fixed-priority order (RefSeq, UniProt, then STRING), and the source was recorded for each locus.

Functional annotations were retrieved from UniProt, InterPro (Paysan-Lafosse et al. 2023), Gene Ontology with evidence codes (Gene Ontology Consortium 2023), and Clusters of Orthologous Genes (Galperin et al. 2025). The structural data combine AlphaFold models colored by per-residue confidence (Jumper et al. 2021; Varadi et al. 2024) with experimental structures cross-referenced in UniProt. Protein-association networks are retrieved live from STRING (Szklarczyk et al. 2023). STRING edges represent functional associations and do not necessarily indicate direct physical interactions. Genomic coordinates, strand orientation, nucleotide sequences, and amino acid sequences were indexed for the built-in genome browser.

To link omics profiles with published work, we compiled a curated index of 657 publications on *Bdellovibrio*, each labeled as a research article, review, preprint, method, or tool. Of these, 94 publications were manually curated at the gene level and linked to 418 loci through 575 short notes. Each note distinguishes experimental findings from speculation: Hypotheses from a discussion are marked as authors’ suggestions, and claims cited from earlier studies are attributed accordingly. Users can employ a built-in suggestion form to submit corrections, missing publications, and new datasets for inclusion in future updates.

### Integrated omics datasets and data processing

The primary quantitative dataset in BdelloBrowser is a tandem-mass-tag proteomic time course of HD100 preying on *Escherichia coli* K-12 MG1655 (Lai et al. 2025). This series spans 11 timepoints from 0 to 420 minutes after first contact with prey and quantifies 2195 proteins (hereafter, the “*E. coli* time course”). For each protein, BdelloBrowser displays the reported log_2_ fold change relative to attack phase, false discovery rate, and relative abundance in parts per million. Each protein is assigned a proteome pattern corresponding to the predation window of its largest significant change (false discovery rate below 0.05 and absolute log_2_ fold change of at least 0.1). The magnitude floor only excludes numerical noise, so phase calls are effectively set by the false discovery rate, which retains significant moderate changes such as the rise of DnaA at 180 minutes (log_2_ fold change 0.82, false discovery rate 4 × 10^-12^). Five grouped windows are used: attack (15 and 30 minutes), growth (45 to 120 minutes), division (180 minutes), exit (240 and 300 minutes), and new attack (360 and 420 minutes). To exclude minor fluctuations, a change is accepted only if the abundance at that timepoint ranks first or second highest in the protein’s series for an increase, or first or second lowest for a decrease. Proteins failing this rule are called flat. In the interactive table, the attack window is split into attachment (15 minutes) and invasion (30 minutes), which together account for 33 of the 2195 quantified proteins.

BdelloBrowser displays the 270 proteins assigned to expression clusters in the original study (Lai et al. 2025), 258 of which are among the 2195 quantified proteins. For unassigned proteins with complete 11-timepoint profiles (1937 eligible proteins), it also provides exploratory clustering. Profiles were grouped by Ward hierarchical clustering of log2 fold changes, with k = 6 selected by a silhouette sweep (clusters N1 to N6). Proteins with silhouette widths below 0.15 were left unassigned, yielding 1468 clustered proteins. Exploratory clusters are labeled explicitly and kept separate from the published groups.

Regarding transcriptomic coverage, the data combine primary transcriptome annotations with uniformly reanalyzed differential expression datasets. Attack-phase and growth-phase classes, transcription start sites, and small RNAs were taken from Karunker et al. (2013). Because small RNAs are intergenic, they are shown as neighborhood context on genes within 2 kb rather than being assigned to a single locus. Five additional published datasets were reanalyzed from raw data. They cover nutrient exposure versus buffer (Dwidar et al. 2017), *Staphylococcus aureus* biofilm exposure (Im et al. 2018), diffusible signal factor treatment in strain 109J (Dwidar et al. 2021), host-independent growth and early prey contact (Lambert et al. 2010), and indole treatment (Dwidar et al. 2015). Because these studies used different platforms and statistical pipelines, we applied one tool per data type: DESeq2 for RNA-seq counts (Love et al. 2014) and limma for microarrays (Ritchie et al. 2015). BdelloBrowser displays only the reanalyzed values. Published author tables were used only to check consistency, with correlations reported in the in-app methodology. For the nutrient-response dataset (Dwidar et al. 2017), DESeq2 median-of-ratios normalization centers the genome-wide distribution (median log_2_ fold change 0.04), consistent with the authors’ relative log expression normalization. Platform types are always labeled, and microarray and RNA-seq values are never plotted on the same axis.

We also included an RNA-seq time course of HD100 preying on *Klebsiella pneumoniae* at 15, 30, 60, 120, 180, and 210 minutes (GEO series GSE112863; hereafter, the “*K. pneumoniae* time course”), which was deposited without an accompanying publication and included with permission from Robert J. Mitchell. Raw counts were reanalyzed with PyDESeq2 version 0.5.4 (Muzellec et al. 2023) relative to 0 minutes (data obtained from predator cells before mixing). Of 3439 genes with reads, 3416 matched a BdelloBrowser locus.

Additional layers capture secretion, genetic fitness, metabolism, and signaling. The secreted proteins comprise 440 predator proteins that were detected by mass spectrometry inside prey that had been killed but not invaded by an entry-defective mutant (Tyson et al. 2024). Predicted signal peptides were taken from UniProt (UniProt Consortium 2025) and labeled as computational predictions, alongside information on membership in the predatosome gene set (Lambert et al. 2010). Data on axenic essentiality and predation fitness were obtained from a transposon-sequencing screen performed in a host-independent mutant of strain 109J (Duncan et al. 2019). Because 109J loci were mapped to HD100 by high-confidence homology, the coverage is only partial, and each locus is linked to its 109J homolog and identity score. Metabolic annotations were derived from the genome-scale model iCH457, which covers 1000 reactions across 455 genes, with each gene annotated to its sub-model and simulated deletion lethality (Herencias et al. 2020). Rotem et al. (2016) identified 84 candidate cyclic di-GMP-binding proteins by capture-compound mass spectrometry. Some of these candidates were reported as operon pairs sharing a single table entry; in such cases, both locus tags were marked, so the 84 candidates correspond to 98 locus tags in BdelloBrowser. Finally, the relevant loci were cross-referenced with three targeted studies on the life cycle and secreted proteome (Dori-Bachash et al. 2008), the histone-fold protein Bd0055 (Hocher et al. 2023), and the CpoB compartment with mosaic adhesive trimer fibers (Caulton et al. 2024).

### Gene set enrichment analysis

Pre-ranked gene set enrichment analysis (Subramanian et al. 2005) was precomputed for every proteomic timepoint and transcriptomic contrast. Users can rank genes by log_2_ fold change or by significance-based statistics and may optionally filter out low-abundance proteins. The tested gene sets included Clusters of Orthologous Genes categories (Galperin et al. 2025) and Gene Ontology terms. Gene Ontology annotations for proteome UP000008080 were downloaded from UniProt and propagated to parent terms along “is_a” and “part_of” relations in go-basic (release 2026-07-26). Sets with identical membership were merged to the most specific term, and sets of five to 500 genes were tested. Enrichment was computed using fgsea version 1.32.2 (Korotkevich et al. 2021), as implemented in clusterProfiler (Yu et al. 2012), with the multilevel method and a fixed random seed. Whenever the multilevel method returned no value, a 100,000-permutation test was used instead. The p-values were adjusted with the Benjamini-Hochberg procedure.

### Analysis of predicted hydrolases

To define hydrolases without manual selection, we used the Gene Ontology and Enzyme Commission annotations embedded in BdelloBrowser, queried through the Gene Ontology and Enzyme Commission filter of its table. Hydrolases were defined as loci carrying an Enzyme Commission number of class 3 or any of the propagated terms “hydrolase activity”, “nuclease activity”, “peptidoglycan muralytic activity”, or “peptidoglycan lytic transglycosylase activity”. The latter three terms add nucleases and lytic transglycosylases that Gene Ontology does not place under hydrolase activity, to yield a total of 529 genes. Because the set includes intracellular metabolic enzymes, ATPases, and GTPases, this count is not directly comparable to the 293 potential lytic proteins estimated from the original genome annotation under a narrower prey-directed definition (Rendulic et al. 2004). Each of the 529 genes was assigned to one class in a fixed-priority order: peptidase, nuclease, glycan- or peptidoglycan-degrading enzyme, lipase or esterase, other carbon-nitrogen hydrolase, acid anhydride hydrolase, and other hydrolase. The first four classes together comprise 251 predicted lytic hydrolases; the Gene Ontology terms and Enzyme Commission subclasses that define each class are listed in Supplementary Table S1. Within this subset, genes encoding proteins with a UniProt signal peptide or detected in the secretome of killed prey (Tyson et al. 2024) were classified as predicted exported lytic hydrolases, yielding 95 candidates. Each set can be rebuilt in the interface, term by term or with a single preset of the table filter, and the scripts archived with the source code reproduce all three sets from the same embedded data.

In the *K. pneumoniae* time course, a gene was considered induced at a timepoint if its adjusted p-value was below 0.05 and its log2 fold change was at least 1; the first such timepoint defined its induction time. Proteome patterns were taken directly from the browser classification. Protein-association partners of the 95 candidates and of the six characterized prey cell-wall-modifying enzymes outside this set were queried from the STRING API at a minimum combined score of 0.4. Edges were filtered to require a score of at least 0.4 in a non-text-mining channel (neighborhood, fusion, co-expression, experimental, or database). Literature coverage came from the embedded index. Every underlying gene value can be inspected interactively in BdelloBrowser, where the above-described table filters select the same 95 genes and Supplementary Table S1 maps each result to its browser view and filter. Class assignments, summary statistics, and figures were produced by Python scripts that read the embedded file directly and are distributed with the source code.

### Statistical analysis

Proportions in the hydrolase analysis were compared using two-sided Fisher’s exact tests. In every test, the background consisted of all other genes measured in the same dataset rather than all catalogued loci. For the *K. pneumoniae* time course, this background was the 3416 loci with reads; this prevented unexpressed genes from inflating the reference set. Three comparisons of transcript induction and proteome timing were specified before analysis and are reported uncorrected with their p-values. Differential expression and enrichment p-values were Benjamini-Hochberg-adjusted as described above, with adjusted p-values below 0.05 considered significant.

## Results

### Integrated multi-omics resource for *Bdellovibrio bacteriovorus*

BdelloBrowser brings together 13 datasets across all 3645 catalogued loci of *Bdellovibrio bacteriovorus* HD100 (Table 1). The layers combine a predation-cycle proteome, seven transcriptomic datasets, a secretome, a transposon-insertion screen, a set of cyclic di-GMP-binding candidates, a genome-scale metabolic model, and a curated literature index. All loci are organized in a main table with 17 filterable columns, linked to individual gene cards (Fig. 1), volcano and scatter plots, a 50-gene comparison basket, a precomputed pathway view, and a built-in genome browser. On each gene card, empty modules are hidden automatically and computational predictions (signal peptides, homology-inferred Gene Ontology terms, structures, and flux-balance calls) are labeled as such to keep them separate from measurements.

**Figure 1.**
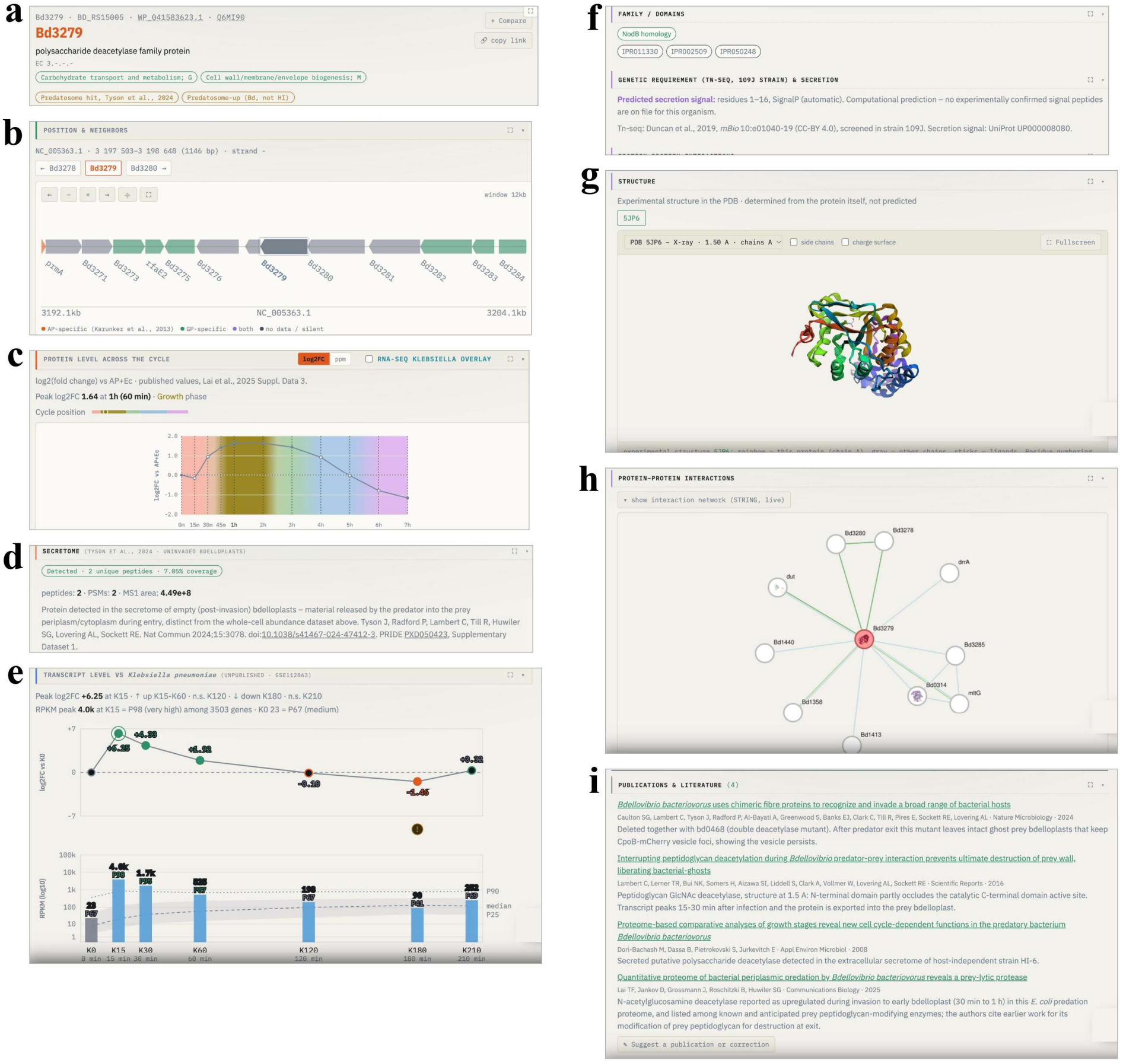
The BdelloBrowser gene card for Bd3279, a predicted peptidoglycan deacetylase. One card integrates all available information for a locus; sections with no data are hidden automatically and computational predictions are labeled as such. (a) Identifiers, product, Enzyme Commission number, functional categories, and dataset badges. (b) Genomic context: coordinates, neighbors and a 12-kb track colored by attack- or growth-phase transcript class (Karunker et al. 2013). (c) Protein abundance across the predatory cycle (Lai et al. 2025), with the peak and its cycle phase named above the chart and the five-phase windows shaded. (d) Detection in the secretome of killed but uninvaded prey, with peptide counts and the PRIDE accession number (Tyson et al. 2024). (e) Transcript level in the *K. pneumoniae* time course (GEO accession GSE112863): fold change at each timepoint is shown above, while absolute expression levels, together with genome-wide percentiles, are shown below. (f) Conserved domains, the predicted secretion signal, and the transposon-insertion screen. (g) Experimental structure, showing the 1.50-Å-resolution crystal structure (PDB 5JP6). (h) The STRING protein-association network, in which edges represent functional associations and do not necessarily indicate direct physical interactions. The network includes two other characterized prey cell-wall enzymes, Bd0314 and Bd3285, and the predicted L,D-transpeptidase Bd1358. (i) Publications linked to the locus, each with a curated note separating what the publication measured from what it inferred. Taken together, the panels show what the resource adds beyond any single dataset: The same gene carries proteomic, transcriptomic, secretion, structural, association, and literature evidence side by side, and each value can be traced to its source. Alt text: Composite screenshot of an example BdelloBrowser gene card, arranged as nine labeled panels in two columns. The left column shows gene identifiers and badges, a genome track with neighboring genes, a line chart of protein abundance across the predatory cycle on shaded phase bands, a secretome detection block, and two transcript charts for the *K. pneumoniae* time course. The right column shows conserved domains with the predicted secretion signal, a three-dimensional ribbon model of the experimental crystal structure, a STRING protein-association network centered on the gene, and a list of four linked publications with notes.

**Table 1.** Datasets integrated in BdelloBrowser.

| **Dataset** | **Strain, prey, and design** | **Platform and accession** | **Contribution in BdelloBrowser** | **Reference** |
|---|---|---|---|---|
| Predation-cycle proteome | HD100 preying on *E. coli* K-12 MG1655; 11 timepoints, 0-420 min | Tandem mass tags; PRIDE PXD056597 | Abundance in ppm and log<sub>2</sub> fold change for 2195 quantified proteins; proteome pattern; the 270 published expression clusters A-I | Lai et al. 2025 |
| Primary transcriptome, attack versus growth phase | HD100; attack-phase cells and 3-hour growth-phase cells | RNA-seq | Attack-phase, growth-phase, both, or silent class per gene; 140 attack-phase-specific transcription start sites over 232 genes; 8 attack-phase-specific small RNAs shown as neighborhood context | Karunker et al. 2013 |
| Predation time course on *Klebsiella pneumoniae* | HD100 preying on a *K. pneumoniae* clinical isolate (strain not specified by the depositors); 7 timepoints, 0-210 min; 21 libraries | RNA-seq; GEO GSE112863 | Log<sub>2</sub> fold change and adjusted p-value against predator cells before mixing, for 3416 mapped loci, plus RPKM; reanalyzed here, no accompanying publication | Im et al. 2021; unpublished, included with the depositor's permission |
| Growth medium versus attack-phase buffer | HD100; 3 versus 3 | RNA-seq; GEO GSE82035 | One contrast, reanalyzed; 3584 loci | Dwidar et al. 2017 |
| *Staphylococcus aureus* biofilm versus attack-phase buffer | HD100; 3 versus 3 | RNA-seq; GEO GSE109687 | One contrast, reanalyzed; 3523 loci mapped | Im et al. 2018 |
| Diffusible signal factor | Strain 109J, not HD100; attack-phase and growth arms, 3 versus 3 each | RNA-seq; GEO GSE150985 | Two contrasts, reanalyzed; 1451 loci mapped through identical protein accessions, so coverage is partial | Dwidar et al. 2021 |
| Early prey contact and host-independent growth | HD100; 30 min after infection and host-independent cells, both against attack phase; 3 versus 3 | NimbleGen microarray; GEO GSE9269 and GSE16034 | Two contrasts, reanalyzed; 3587 loci; the 6 published predatosome gene sets shown as gene-card badges | Lambert et al. 2010 |
| Indole response | HD100; 1 mM and 2 mM indole against untreated, 30 min | Agilent microarray; GEO GSE52455 | Two contrasts, reanalyzed; 3207 loci; 14 published gene-function groups shown as badges | Dwidar et al. 2015 |
| Secretome of killed but uninvaded prey | Predator proteins recovered from prey cells that the invasion-defective delta-*bd0875* mutant killed but did not enter | LC-MS/MS; PRIDE PXD050423 | 440 proteins flagged as secreted, matched by UniProt accession | Tyson et al. 2024 |
| Transposon-insertion screen | Host-independent mutant of strain 109J; prey *E. coli* and *V. cholerae*, planktonic and biofilm | Tn-seq; Data Sets S3-S5 | Axenic essentiality for 146 mapped loci, a 136-gene predation-fitness panel and 11 phenotyped genes; 281 of 3645 loci covered, mapped to HD100 by high-confidence homology | Duncan et al. 2019 |
| Cyclic di-GMP binding candidates | HD100; attack-phase and host-independent cultures | Capture-compound mass spectrometry | 84 candidate binding proteins, shown on 98 locus tags, labeled as known or novel candidates | Rotem et al. 2016 |
| Genome-scale metabolic model iCH457 | *In silico* reconstruction; 1000 reactions, 455 genes, 3 compartments | Flux balance analysis | Sub-model tag per gene, predatory or host-independent, and whether an *in silico* deletion abolishes growth; a prediction, not a measurement | Herencias et al. 2020 |
| Literature index | Publications on *Bdellovibrio*, curated for this resource | Manual curation | 657 indexed publications labeled by kind; 94 manually curated at the gene level and linked to 418 loci through 575 per-gene notes | This work |

### Screening predicted exported hydrolases across the predatory cycle

To demonstrate how BdelloBrowser works in practice, we asked when during the predatory cycle (Fig. 2a) *Bdellovibrio bacteriovorus* produces its predicted hydrolytic enzymes, and which exported candidates remain unstudied. We reasoned that enzymes attacking the prey must be exported and that many should be made soon after contact, so we began with a genome-wide view and then narrowed the candidates one dataset at a time. Opening the precomputed pathway view, without pre-selecting any genes, immediately separated the temporal programs in the *K. pneumoniae* time course (Fig. 2b; browser views indexed in Supplementary Table S1). At 15 minutes, “peptidase activity” (145 genes), “serine-type endopeptidase activity”, and “peptidoglycan metabolic process” are all strongly enriched, led largely by exported peptidases and L,D-transpeptidases. All three terms lose enrichment by 60 minutes, and “peptidase activity” becomes depleted at 180 minutes. A second transcriptional wave follows later: “Nuclease activity” is enriched at 60 and 120 minutes, while “amino acid catabolic process” and related catabolic sets are enriched from 60 to 180 minutes. Clicking the ranked member list directly in the pathway view revealed an important distinction in the nuclease signal: Its top-ranked genes are DNA polymerase III subunit PolC, exonuclease RecJ and ribonucleases P, III, and HII, which act in predator replication and RNA processing. Although the secreted nuclease, Bd0934, is present in the set, it does not drive the enrichment, so this signal cannot be read as reflecting solely degradation of prey DNA. In the proteome pathway view, enrichment shifts slightly later. “Carboxypeptidase activity” and “peptidoglycan metabolic process” are enriched from 30 to 120 minutes and depleted at 360 to 420 minutes, whereas “serine-type endopeptidase activity” is depleted at 15 minutes and enriched at 180 minutes.

**Figure 2.**
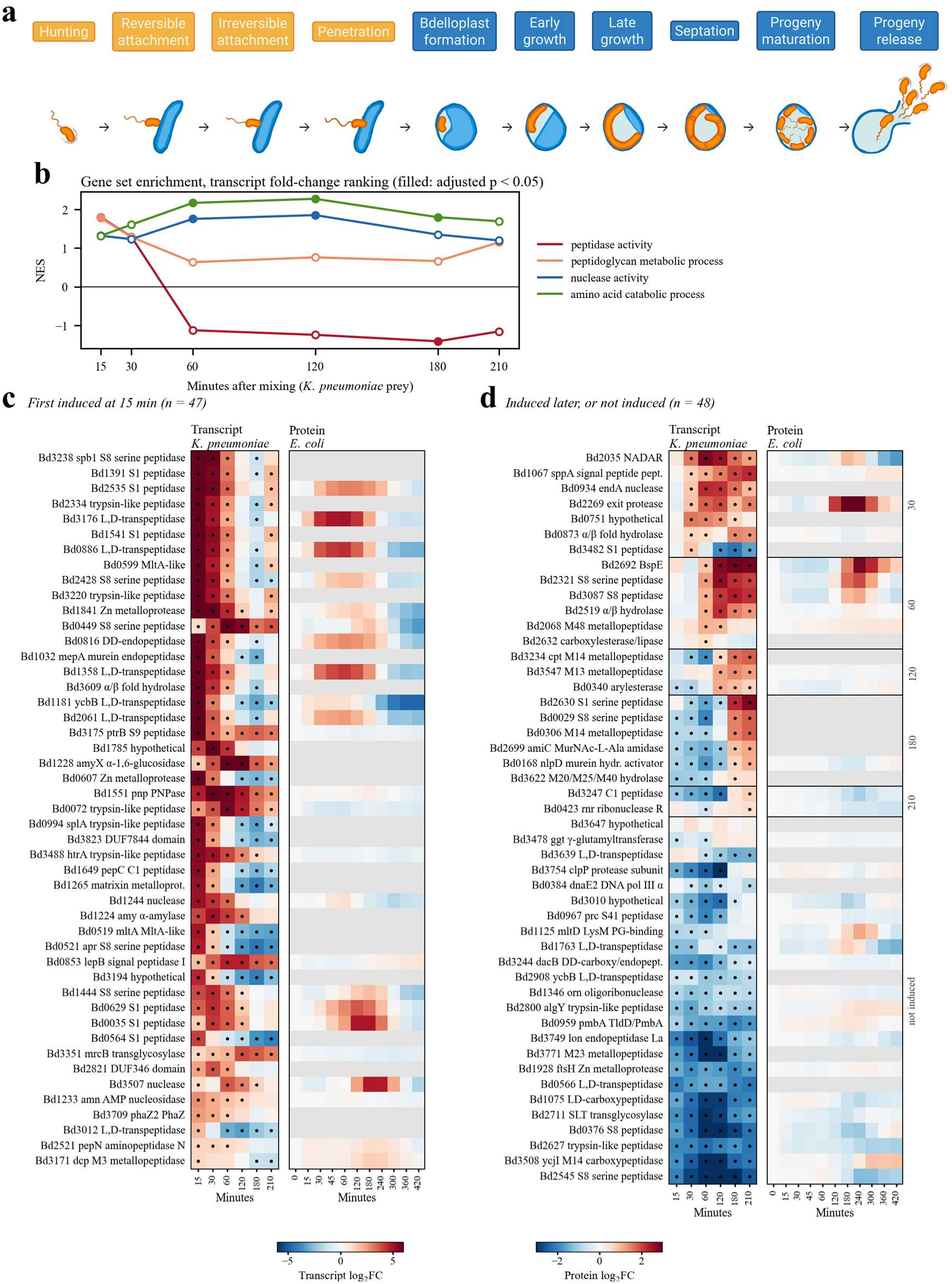
Timing of predicted exported lytic hydrolases. (a) Linear schematic of the *B. bacteriovorus* life cycle, from a free-swimming attack-phase cell through attachment, penetration, bdelloplast formation, and growth inside the prey to septation, progeny maturation, and release. Orange labels mark stages outside the prey, and blue labels mark stages inside the bdelloplast. (b) Normalized enrichment scores for selected Gene Ontology terms across the *K. pneumoniae* time course, with genes ranked by log_2_ fold change; filled symbols indicate an adjusted p-value below 0.05. The curves separate an early peptidase and cell-wall program from later nucleic acid and amino acid catabolic programs; as noted in the Results, the later nuclease signal is driven mainly by predator replication and RNA processing enzymes and should not be interpreted as reflecting prey DNA degradation alone. (c, d) Each row represents one of the 95 predicted exported lytic hydrolases, labeled with its locus tag, its gene symbol where assigned, and abbreviated product name. The genes are divided into the two panels by when they are first induced in the *K. pneumoniae* transcriptome, and both panels show two measurements side by side: transcript log_2_ fold change in the *K. pneumoniae* time course, relative to predator cells before mixing (GEO accession GSE112863), and protein log_2_ fold change relative to the attack phase in the *E. coli* time course (Lai et al. 2025). These datasets come from independent experiments on different prey species and should not be read as matched transcript and protein measurements. Dots mark transcript changes with an adjusted p-value below 0.05 and an absolute log_2_ fold change of at least 1; gray cells mark the 39 proteins that were not quantified. (c) The 47 genes significantly induced at 15 minutes after mixing with prey, sorted by maximal induction. Nearly half of the candidate arsenal is therefore induced at the first measured timepoint rather than showing later induction across the cycle, yet most of these rows remain pale or gray in the protein columns. Since early transcript induction is often not matched by a measurable change in protein abundance, a screen based on the proteomic data alone would have missed a substantial part of this set. (d) The remaining 48 genes, grouped by the first timepoint of significant induction, indicated in minutes at the right edge and separated by horizontal lines, with the genes never significantly induced at the bottom. Alt text: Four-panel figure. (a) A horizontal strip of ten cartoon stages of the predator life cycle, each with a colored label and joined by arrows, from a single swimming predator to progeny leaving the lysed bdelloplast. (b) A line chart of normalized enrichment scores for four gene sets across the *K. pneumoniae* time course: Peptidase activity is high at 15 minutes and negative from 60 minutes, whereas nuclease activity and amino acid catabolic process stay positive from 60 to 180 minutes. (c, d) Heatmaps of the 95 predicted exported lytic hydrolases, 47 rows in panel c and 48 in panel d, with each row labeled with its locus tag, gene symbol, and product name. Within each panel, a six-column transcript heatmap for 15 to 210 minutes after *K. pneumoniae* exposure sits beside an 11-column protein heatmap for 0 to 420 minutes after *E. coli* exposure. Red indicates induction, blue indicates repression, and gray indicates proteins that were not quantified. Note that although every row of panel c is red in the first transcript column, many of the same rows are gray in the protein columns.

To resolve this pathway-level signal into individual genes, we moved to BdelloBrowser’s table and narrowed the genome with its column filters alone (Supplementary Table S1). The Gene Ontology and Enzyme Commission filter returns 529 annotated hydrolases. As a whole, these 529 loci show no distinct proteomic timing relative to the rest of the genome, because intracellular ATPases, GTPases, and central metabolic enzymes dominate the set. Restricting the same filter to the four lytic classes (peptidases, nucleases, glycan-degrading enzymes, and lipases or esterases) leaves 251 genes. Requiring a predicted UniProt signal peptide or detection in the prey secretome (Tyson et al. 2024) in the secretion filter then leaves 95 predicted exported lytic hydrolases (Fig. 2c, d). In the *K. pneumoniae* time course, nearly half of these 95 genes (49%) are induced by 15 minutes after mixing with prey (Fig. 2c). That proportion is well above those found for both all other expressed genes (30%, p = 1.7 × 10^-4^) and all other exported proteins (36%, p = 1.0 × 10^-2^). Over the full 210-minute series, 75% of the 95 genes reach significant induction at one or more timepoints.

To compare this early transcriptional wave with protein abundance, we examined the same 95 loci in the *E. coli* time course, as shown beside the transcript data in both panels (Fig. 2c, d). These two series originate from independent experiments conducted using different prey species and therefore represent complementary datasets rather than matched transcript and protein profiles. On each gene card, BdelloBrowser displays both series on a shared time axis. The five proteome windows correspond approximately to the developmental stages shown in Fig. 2a: attack, encompassing hunting, attachment, and penetration; growth, encompassing bdelloplast formation and growth inside the prey; division, corresponding to septation; exit, encompassing progeny maturation and release; and new attack, corresponding to the emergence of new attack-phase cells. In total, 56 of the 95 proteins have quantitative values in the proteome dataset, whereas the remaining 39 were not quantified. Among the 56 quantified proteins, 23 show their largest significant change as an increase during the cycle, spanning growth (7 proteins), division (6 proteins), exit (6 proteins), and the new attack phase (4 proteins). Growth-phase increases (45 to 120 minutes) are significantly enriched among exported hydrolases relative to all other quantified proteins (12% versus 4%, p = 8.8 × 10^-3^). Several candidates show marked protein accumulation in the protein-abundance heat maps in Figure 2. Growth-phase peaks are seen for the L,D-transpeptidases, Bd3176 (log_2_ fold change +2.50), Bd0886 (+2.22), and Bd1358 (+2.11), together with the S1 peptidases, Bd0629 (+1.86) and Bd2535 (+1.52). Later division- and exit-phase peaks are seen for Bd2269 (+3.47 at 180 minutes), Bd2692 (+2.86 at 240 minutes), Bd0035 (+2.46 at 180 minutes), and the nuclease Bd3507 (+2.41 at 180 minutes).

We next asked which of these candidates have already been studied. Adding the Literature filter (number of linked publications) to the same table view divides the 95 genes into 30 with linked studies and 65 without any linked publication in the index (**Fig. 1**). The 30 linked genes act as a check on the screen, because they include characterized enzymes from across the cycle. Two prey peptidoglycan-remodeling enzymes, the D,D-endopeptidase, Bd0816 (Lerner et al. 2012), and the L,D-transpeptidase, Bd0886 (Kuru et al. 2017), are induced at 15 minutes in the *K. pneumoniae* time course and rise at 60 minutes in the proteome. Late in the cycle, the serine protease Bd2269 peaks at 180 minutes, consistent with its demonstrated role in progeny exit (Lai et al. 2025). The same 30-gene subset also contains the secreted nucleases, Bd1244, Bd0934, and Bd3507. All three are induced at 15 to 30 minutes but their deletion mutants still prey normally (Lambert and Sockett 2013; Bukowska-Faniband et al. 2020), confirming that early timing can be used to prioritize candidates but does not prove essentiality.

Checking the curated literature layer also showed where the annotation-based filters fall short: Six characterized enzymes that modify the prey cell wall were not included in the list of candidates, for three different reasons. The D,D-endopeptidase, Bd3459 (Lerner et al. 2012), is a predicted peptidase but lacks any predicted signal peptide, even though the live STRING panel on its gene card recovers its experimental interaction with the self-protection protein, Bd3460 (Lambert et al. 2015). The peptidoglycan deacetylases, Bd0468 and Bd3279 (Lambert et al. 2016), are among the 529 hydrolases, exported, and induced at 15 minutes in the *K. pneumoniae* time course; however, deacetylases fall outside the four lytic classes. The remaining three lack the annotations needed by the filter: The L,D-transpeptidase, Bd1176 (Kuru et al. 2017), is annotated in RefSeq only as a hypothetical protein; the septum-cleaving lytic transglycosylase, Bd3285 (Banks et al. 2023), carries no Gene Ontology term; and the lysozyme-like DslA (Bd0314), which cleaves the deacetylated prey wall and is needed for timely exit from prey (Harding et al. 2020), is listed only as a transglycosylase domain protein. All six of these genes are recovered directly through the literature notes on their gene cards. Lai et al. (2025) previously noted the early proteomic rises of Bd0816, Bd3459, Bd0886, and Bd1176. These four enzymes and Bd3285, all of which act during prey invasion, increase in the proteome between 45 and 60 minutes and are induced at 15 minutes in the independent *K. pneumoniae* time course.

Having established that the analysis recovered the expected temporal profiles of the previously characterized enzymes, we next turned to the 65 candidates without a linked publication and narrowed them further with the remaining datasets. Overlaying their profiles in the comparison basket first yielded peptidase leads. Among them, Bd1358 is an unstudied L,D-transpeptidase with the same timing as Bd3176 (gene induced at 15 minutes, protein rising at 60 minutes); the early expression of Bd3176 was noted previously (Lai et al. 2025). Several strongly induced exported serine peptidases, including Bd3238 (*spb1*), Bd2334, and Bd1541, reach log_2_ fold changes of 7.4 to 7.7 at 15 minutes in the *K. pneumoniae* time course yet were not quantified in the proteome. Checking the remaining integrated datasets on their gene cards suggests that this absence reflects limits of proteomic detection or export rather than a *K. pneumoniae*-specific effect. All three genes are significantly upregulated upon exposure to *Staphylococcus aureus* biofilms (log_2_ fold change +0.88 to +1.31, adjusted p < 0.02; Im et al. 2018) but are repressed in axenic nutrient broth relative to buffer (log_2_ fold change -1.38 to -3.19, adjusted p < 3 × 10^-4^; Dwidar et al. 2017). In addition, Bd1541 was directly detected by mass spectrometry in the prey secretome during *Escherichia coli* predation (Tyson et al. 2024). This provides physical evidence that the protein is synthesized and exported even though it is absent from the whole-cell proteome.

Timing alone cannot reveal the target(s) of an enzyme, so we next examined the STRING networks for the same 65 candidates. Most of the STRING links among the exported hydrolases rested solely on text mining of co-mentioned expression studies. Filtering for non-text-mining evidence (conserved neighborhood, gene fusion, co-expression, experimental, and curated databases) isolated a strong link between two unstudied glycoside hydrolase family 13 enzymes that were also not quantified in the proteome. Bd1224 (480 amino acids) carries a predicted 24-residue signal peptide with alpha-amylase catalytic and C-terminal domains. Bd1228 (887 amino acids) carries a predicted 29-residue signal peptide with pullulanase-type alpha-1,6-glucosidase domains and was detected in the prey secretome (Tyson et al. 2024). Opening this region in the built-in genome browser revealed the genomic organization behind the link: Bd1224 and Bd1228 flank a contiguous same-strand block encoding the ABC transporter subunits, *malK* (Bd1225), *malG* (Bd1226), and *malF* (Bd1227). A ROK-family glucokinase gene, *glk* (Bd1223), sits adjacent to the block, and a maltoporin gene, *lamB* (Bd1230), lies on the opposite strand. Biochemical work previously showed that this Bd1225-Bd1227 transporter, whose maltose-binding domain is fused to MalF, imports maltose and linear maltodextrins (Licht et al. 2019).

The remaining gene-card layers reinforce this context. Neither enzyme is covered by the partial 109J transposon screen, but *glk* (Bd1223) is assigned to glycolysis and gluconeogenesis in the predatory sub-model of iCH457 (Herencias et al. 2020). Across transcriptomes, the whole locus responds coordinately. In the *K. pneumoniae* time course, both hydrolases and *glk* are induced at 15 minutes, followed by the transporter and porin at 30 minutes (log_2_ fold changes of 4 to 6 within 2 hours). All seven genes are also significantly upregulated in nutrient broth relative to buffer (Dwidar et al. 2017), and *glk*, *malK*, and *lamB* are classified as being growth-phase-specific (Karunker et al. 2013). In the proteome, the transporter, glucokinase, and porin show modest rises at 180 minutes.

Taken together, these layers converge on a testable function. Maltodextrins are short chains of glucose residues linked primarily by α-1,4 bonds and can be generated during the partial degradation of branched α-glucans, such as glycogen. The predicted domain architecture suggests that the two enzymes have complementary activities on these polymers: Bd1224 is predicted to cleave internal α-1,4 linkages, whereas the pullulanase-type Bd1228 would hydrolyze the α-1,6 branch points that α-amylases cannot cleave. The resulting oligosaccharides would then become substrates for the uptake system, while the glucose released following further degradation would be phosphorylated by Glk and enter glycolysis. We therefore propose that this locus may contribute to the degradation and uptake of α-glucans available to the predator. In this model, the two candidate hydrolases, both predicted to be exported, would act on the polymers outside the predator cytoplasm, independently of the uptake machinery, although their precise site of action remains to be established. The porin and transporter would then facilitate the passage of the resulting products into the predator cell.

Annotation alone identifies Bd1224 as an alpha-amylase, so the contribution of the integrated view is not to establish the enzyme class but to provide a broader context for its potential function, which no single dataset supplies. STRING linked the two enzymes to each other, the genome browser revealed their proximity to the transporter genes, and the secretion data indicated that Bd1224 is predicted to be exported, whereas Bd1228 is both predicted to be exported and detected in the prey secretome. The transcriptomes showed the locus responding as a unit and being induced within 30 minutes of mixing with prey and again in nutrient broth. The proteome then showed the porin, transporter, and glucokinase rising late in the cycle, and the metabolic model tied the glucokinase to glycolysis. Notably, the two hydrolases themselves were never quantified in the proteome, so a proteome-only search would have missed them, just as it missed the serine peptidases described above.

## Discussion

By integrating transcriptomic and proteomic profiles with secretion data, functional annotations, protein association networks, and curated literature at the individual-gene level, BdelloBrowser enables researchers to identify candidate functions, connect complementary lines of evidence, and prioritize previously uncharacterized proteins for experimental investigation. The precomputed pathway view separated an early peptidase and cell-wall program from later catabolic pathways and exposed the predator-housekeeping bias in the nuclease set. Narrowing the genome to 95 exported lytic hydrolases with the table’s annotation, secretion, and literature filters, without leaving the browser, then yielded findings that could not be accessed using any one of these datasets alone. Pairing the *E. coli* proteome (Lai et al. 2025) with the *K. pneumoniae* transcriptome, other published transcriptomes, and curated literature recovered characterized prey cell-wall-modifying enzymes that were missed by the annotation-based filters, such as DslA, Bd1176, and Bd3285. The same combination highlighted the unstudied L,D-transpeptidase, Bd1358, and suggested proteomic detection limits as a likely reason why the strongly expressed serine peptidases, Bd3238, Bd2334, and Bd1541, are missing from the proteome. Adding STRING networks and genomic context then highlighted Bd1224 and Bd1228 next to the maltodextrin transport locus (Bd1223-Bd1230). At each step, the consideration of a new layer either removes candidates or adds independent support, such that the final shortlist rests on several lines of evidence rather than on one dataset. Every underlying gene card can be inspected interactively without programming and traced directly to its source dataset or publication.

Beyond the screening workflow demonstrated above, BdelloBrowser supports other entry points depending on a researcher’s question. Users starting from specific targets can search by locus tag, RefSeq identifier, gene symbol, UniProt accession, or free text, or they can paste an entire gene list from another study. Exact symbol matches are ranked first, so querying *parA* returns the three ParA paralogs ahead of descriptions merely mentioning them. Gene cards also record symbol provenance wherever RefSeq, UniProt, and STRING disagree. The platform enables genome-wide visualization and comparison of differential gene expression across any two selected experimental contrasts, either within a single dataset or across different datasets. Furthermore, the comparison basket provides a convenient way to examine the expression patterns of up to 50 selected genes simultaneously in a single chart. Clicking any published or exploratory cluster retrieves its full membership, and any filtered table or sequence set can be exported as CSV, XLSX, or FASTA files for downstream work.

Rather than duplicating general-purpose databases, BdelloBrowser links directly to UniProt, InterPro, STRING, AlphaFold, and primary repositories, and thus focuses on organism-specific multi-omics integration and curated literature. Just as importantly, BdelloBrowser is built to evolve with the *Bdellovibrio* community. Through the built-in suggestion form, researchers can report annotation errors, flag missing publications, and propose newly generated datasets to be reviewed and incorporated into versioned, archived releases. The resource is maintained by the authors, who plan to issue updated releases at regular intervals, each incorporating an updated literature index and newly published datasets. Every release is deployed at the same address, archived on Zenodo under its own digital object identifier, and distributed under a permissive license, ensuring that earlier versions remain accessible and citable. BdelloBrowser is not a closed installation running on institutional hardware: its complete source code, data-processing scripts, and processed datasets are publicly available. The entire resource is packaged as a single standalone file that requires no server to run. Anyone can download, archive, fork, rehost, or develop it. Each archived version remains fully functional independently, so the resource does not depend on any single laboratory or web address while providing users with a common entry point.

The availability of high-resolution time-course omics and chromosome-level datasets in *Bdellovibrio* is expanding rapidly. A recent example is a time-resolved transcriptomic and Hi-C chromosome conformation study across the predatory lifecycle (van Raaphorst et al. 2025), which represents exactly the kind of dataset that future releases of BdelloBrowser are designed to absorb. Near-term priorities include incorporating such new time-course datasets across additional prey species and conditions, adding genome-wide genetic screens performed directly in HD100, and continuously extending gene-level literature curation. We also plan to compile a catalog of available *B. bacteriovorus* strains, including the culture collections and laboratories from which they can be obtained, thereby allowing genes of interest to be linked directly to strains in which their functions can be experimentally investigated. As the browser grows in data and functionality, we also plan to add step-by-step guides and practical tutorials for common multi-omics workflows, lowering the barrier for wet-lab researchers. Over the longer term, it will become increasingly valuable to expand BdelloBrowser beyond laboratory strain HD100 to additional *Bdellovibrio* strains, environmental isolates, and eventually the wider group of *Bdellovibrio*-and-like organisms, as comparative genomes and multi-omics datasets accumulate.

Finally, users should keep several practical limits in mind when interpreting the integrated datasets. BdelloBrowser places studies from different strains, prey species, and platforms side by side and labels their origin, but it does not remove biological or technical differences between them. In the hydrolase case study, for example, the transcriptomic and proteomic time courses were obtained in independent experiments using two different prey species; therefore, the two datasets are complementary rather than directly matched. Functional annotation of *B. bacteriovorus* also relies heavily on homology, with most Gene Ontology terms inferred computationally rather than having been demonstrated experimentally, which is why evidence types are shown explicitly. Because the strain 109J transposon screen maps only partially to HD100, the absence of a fitness call cannot be read as evidence of dispensability. Three specific caveats apply to the hydrolase case study. First, the proteomic dataset quantified 2195 of 3645 loci. Thus, a missing protein value (including for 39 of the 95 exported candidates) indicates a lack of quantification rather than biological absence. Second, the candidate set inherited the gaps of the existing annotation: enzymes without Gene Ontology or Enzyme Commission terms, such as DslA, Bd1176, and Bd3285, were missed, and signal peptide predictions were incomplete, as seen for Bd3459. Third, a gene without a linked publication simply lacks an entry in our current curated literature index, so the 65 unlinked candidates served as a screening aid rather than an exhaustive bibliographic claim. Experimental genetic analysis remains an essential step for establishing gene function: BdelloBrowser is designed to help researchers choose the most informative next experiment(s).

## Data availability

BdelloBrowser version 1.0.3 is freely available at https://vaceratti.github.io/BdelloBrowser/. The source code, the analysis scripts, and the per-gene tables generated for the case study are released under the MIT License and are available at https://github.com/Vaceratti/BdelloBrowser. The software is archived on Zenodo as release v1.0.3 (Milcarz and Zakrzewska-Czerwińska 2026; https://doi.org/10.5281/zenodo.25023389). Third-party datasets embedded in the browser are not covered by this license and remain subject to the terms and conditions of their respective original sources. All integrated datasets are publicly available from their original sources and are listed in Table 1. Proteomic data are available through PRIDE under accessions PXD056597 (Lai et al. 2025) and PXD050423 (Tyson et al. 2024). Transcriptomic data are available from GEO under accessions GSE82035 (Dwidar et al. 2017), GSE109687 (Im et al. 2018), GSE150985 (Dwidar et al. 2021), GSE9269 and GSE16034 (Lambert et al. 2010), and GSE52455 (Dwidar et al. 2015). The remaining datasets were obtained from the supplementary material of the cited publications. The *Klebsiella pneumoniae* predation time course (GEO GSE112863; Im et al. 2021) is publicly deposited but remains unpublished and is included with the depositor’s permission. Supplementary Table S1 lists the results of the hydrolase case study, together with the corresponding BdelloBrowser views and filters in which the underlying values can be inspected.

## Acknowledgments

We thank Simona G. Huwiler and the members of her research group for their feedback on BdelloBrowser. We thank members of the Department of Molecular Microbiology, especially Bernhard Kepplinger, Marcin Wolański and Agnieszka Strzałka for their assistance. We thank Robert J. Mitchell for permission to include the *Klebsiella pneumoniae* predation time course (GEO series GSE112863), which his group deposited but has not published. We also thank the authors of all other integrated datasets for making their data publicly available. Claude Opus 5.5, Claude Opus 5, and Claude Sonnet 5.5 (Anthropic) were used to assist with code editing and refinement, as described in Materials and Methods. The authors reviewed and edited all outputs and take full responsibility for the final content.

